# scMultiSDE: Learning stochastic developmental dynamics from unpaired multimodal single-cell data

**DOI:** 10.64898/2026.11.28.769723

**Authors:** Hanwen Xing, Christopher Yau

## Abstract

Measuring multiple molecular modalities in single cells across developmental time can reveal how cellular programmes unfold, but such data are usually unpaired across modalities and time points, and irregularly sampled. Existing integration methods treat developmental data as a single static collection, while methods that model dynamics either take a single modality as input or rely on deterministic dynamics and cell-level matching whose cost grows at least quadratically with the number of cells. Here we propose `scMultiSDE`, a probabilistic model that learns a shared latent space and the developmental dynamics on it from unpaired multimodal single-cell data. A multimodal variational autoencoder maps each modality into the shared space, aligning modalities by matching their latent distributions within each developmental stage, and a latent neural stochastic differential equation, trained jointly with the autoencoder, transports the shared latents along developmental time. Because no cell-level coupling is required, the model scales to large atlases with standard minibatch training. On four public multi-omic developmental datasets, `scMultiSDE` ranked first or second in 23 of 27 comparisons against six existing methods. Applied to a human prefrontal cortex atlas of more than 240,000 nuclei, it aligned most cell types across modalities, recovered expected developmental destinations for glial lineages, and reconstructed known developmental expression programmes in held-out donors, including from chromatin accessibility alone.

## 1 Introduction

Single-cell developmental atlases provide increasingly detailed snapshots of the molecular changes accompanying cellular differentiation and tissue maturation [1–6]. Yet reconstructing the underlying developmental dynamics from these observations remains a fundamental challenge. Cells are typically profiled at a single time point, leaving their developmental trajectories unobserved, while distinct molecular modalities, such as gene expression and chromatin accessibility, are often measured in different cells. Consequently, neither the correspondence between modalities nor the transitions connecting successive developmental populations are directly observed. These difficulties are compounded by irregular temporal sampling, differences in population composition and missing modalities. Integrating such data therefore requires more than aligning molecular representations: it requires inferring how heterogeneous cell populations evolve through a shared molecular state space, potentially giving rise to multiple developmental outcomes [7].

Existing approaches address multimodal integration and developmental dynamics largely as separate problems. Methods for unpaired multimodal integration align cells through shared features, manifold matching or distributional representations [8–12], but generally do not model temporal evolution. Conversely, methods for reconstructing developmental trajectories, including optimal transport and neural differential equation approaches, infer population dynamics from successive observations but typically operate on a single modality [13–17]. More recently, scMultiNODE [18] combined multimodal integration with temporal modelling by aligning unpaired RNA and ATAC measurements using Gromov–Wasserstein optimal transport before fitting a neural ordinary differential equation. However, its reliance on cell-level matching limits scalability, while its deterministic formulation cannot represent multiple stochastic outcomes from the same initial molecular state.

Here we introduce `scMultiSDE`, a probabilistic framework that addresses both problems jointly. It aligns unpaired modalities by matching their distributions within each developmental stage, rather than matching individual cells, and models how cell populations evolve through the resulting shared space with a neural stochastic differential equation (SDE), so that multiple developmental outcomes can emerge from the same initial state. Acroos four developmental multi-omic datasets, `scMultiSDE` matches or exceeds six existing integration methods on most metrics. Applied to a human prefrontal cortex atlas of more than 240,000 nuclei, it recovers biologically plausible developmental trajectories and reproduces known developmental expression programmes in held-out data, including from chromatin accessibility alone.

## Results

### Overview of scMultiSDE

`scMultiSDE` is a probabilistic multimodal temporal-integration model that aims to learn embeddings and dynamics from irregularly sampled, unaligned multimodal longitudinal measurements. In the first stage, `scMultiSDE` learns a shared latent representation of the unpaired modalities using a multimodal variational autoencoder (VAE). Modality-specific encoders map observations into a common latent space through a shared fusion network, while modality-specific decoders reconstruct the original measurements. Training combines the standard VAE objective [19] with neighbourhood-preserving regularisation [20] and stage-specific distributional matching to align modalities without cell-level correspondence. Next, `scMultiSDE` models developmental dynamics in the shared latent space using a neural stochastic differential equation (SDE) [21]. The SDE transports latent cell populations between developmental stages, while the VAE is jointly fine-tuned to capture temporal variation. Together, these stages provide an integrated representation of multimodal observations and their stochastic evolution over developmental time. A schematic illustration of the modelling architecture can be found in Figure 1.

**Figure 1:**
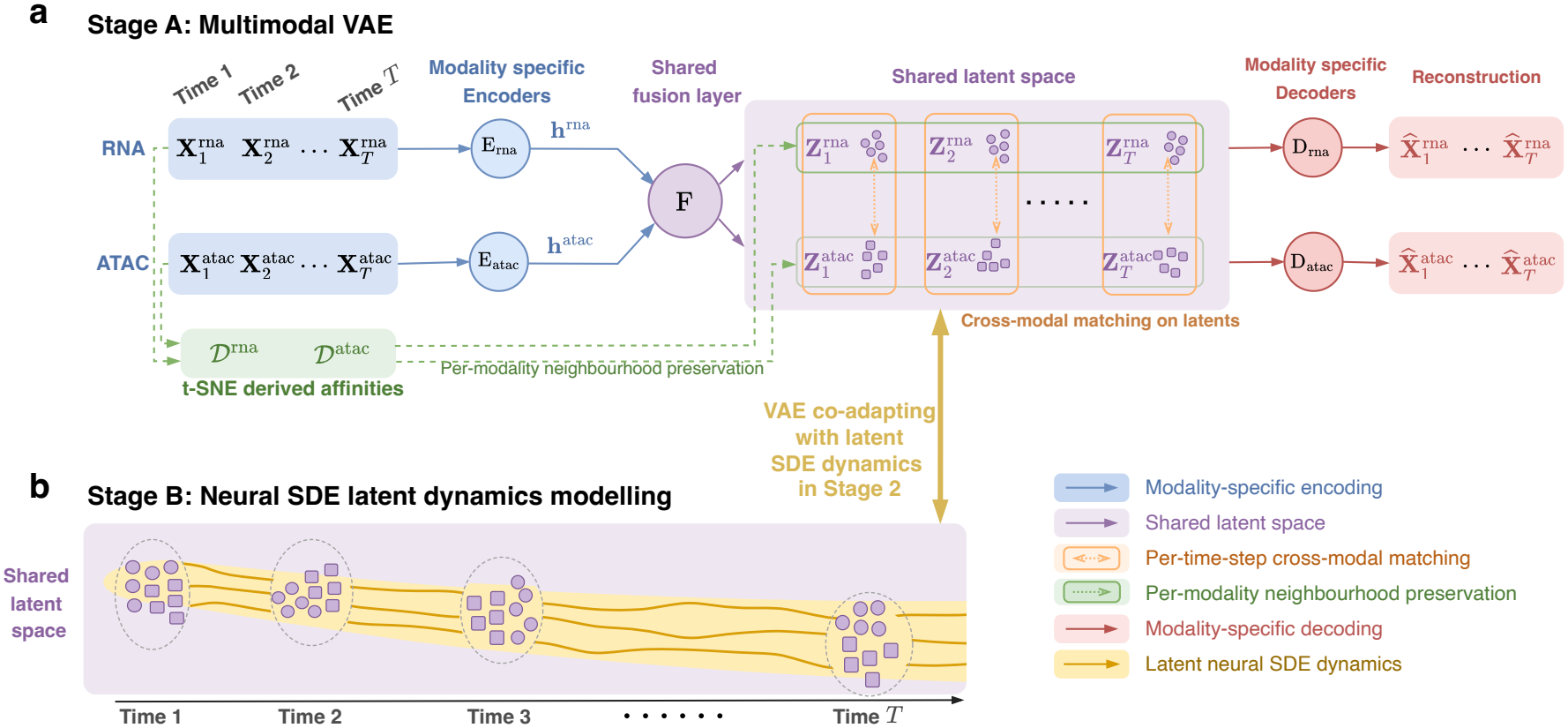
Schematic overview of scMultiSDE. (a) Multimodal representation learning (Stage A). Modality-specific encoders map RNA and ATAC measurements into a shared latent space, from which the original measurements are reconstructed. Cross-modal distribution matching aligns the modalities at each developmental stage, while neighbourhood-preserving regularisation maintains local cellular structure. (b) Stochastic developmental modelling (Stage B). A neural stochastic differential equation models the evolution of cell populations through the shared latent space. The model is jointly refined to match observed developmental distributions while preserving the learned multimodal representation.

### Benchmarking against existing integration methods

We first evaluated whether `scMultiSDE` could accurately integrate unpaired molecular modalities while preserving developmental and cell-type structure. We benchmarked the method on four published developmental multiomic datasets spanning human cortex, human brain organoids, Drosophila embryos and mouse neocortex [2, 3, 5, 6]. Using the benchmark established by scMultiNODE [18], we compared `scMultiSDE` against six existing integration methods (scMultiNODE, SCOTv1, SCOTv2, Pamona, UnionCom and uniPort) under matched experimental settings. All methods were evaluated without using cell-type or lineage annotations during training, with a shared latent dimensionality of 50.

We assessed integration performance using seven metrics spanning four aspects of representation quality: temporal consistency, preservation of cell-type structure, cross-modal alignment and rare-cell-type resolution. These metrics evaluate whether the shared latent space retains developmental information, preserves biologically meaningful cellular distinctions and aligns corresponding populations across modalities. Metric definitions and implementation details are provided in Methods.

Across the four datasets, `scMultiSDE` ranked first or second in 23 of 27 dataset–metric comparisons (Figure 2), demonstrating consistently competitive performance across these complementary criteria. Results were averaged over three independent runs. The RNA rare-cell-type silhouette score was omitted for the Drosophila dataset because the rarest cell type contained only five cells.

**Figure 2:**
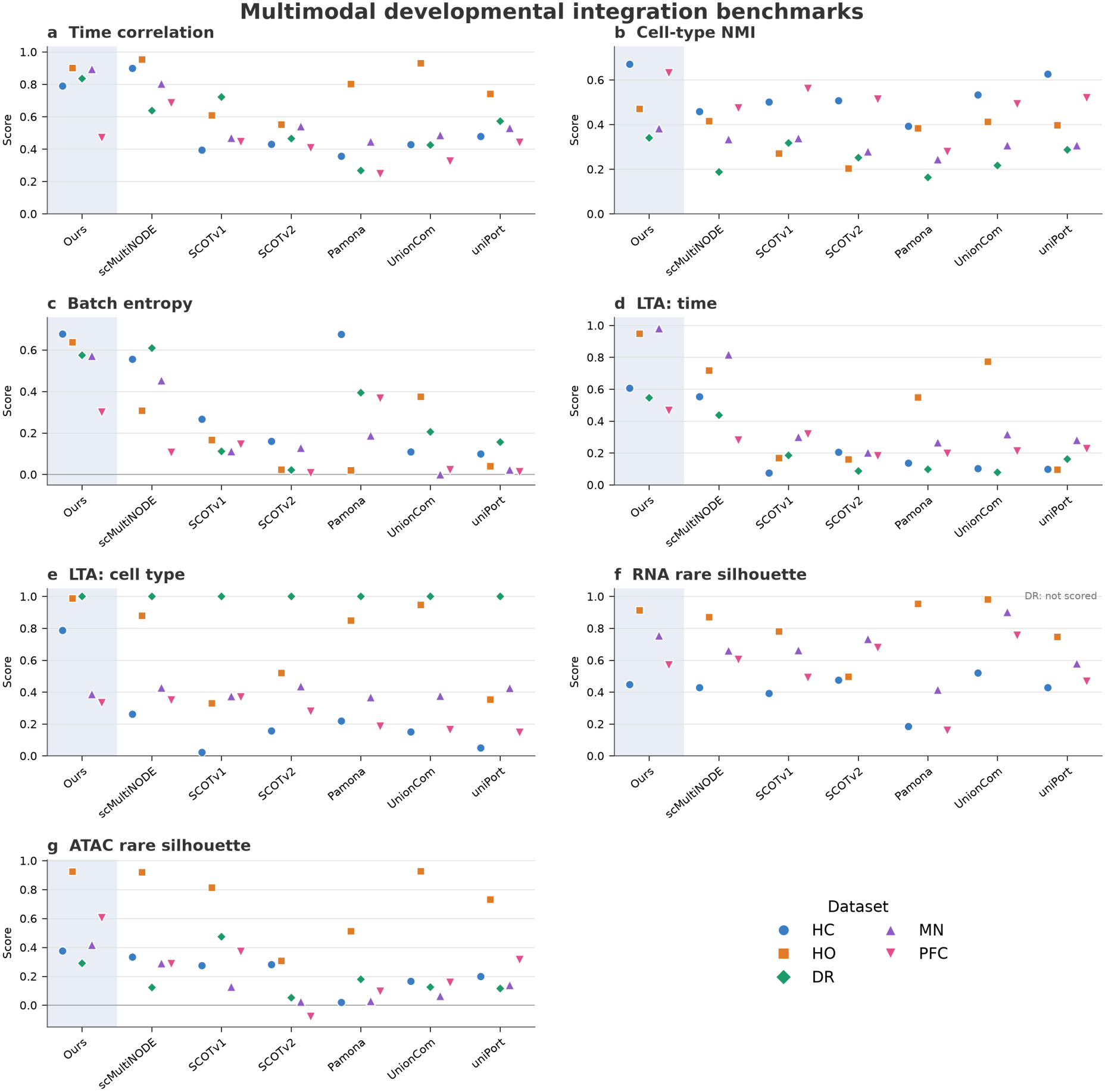
Benchmarking results on different datasets. Metrics of different methods are reported as dot plots. Each panel corresponds to one metric. Within each panel, columns correspond to methods, and dots correspond to datasets, indicated by different colours and marker shapes. We did not report the DR result in panel (f) as the rarest cell types of the RNA modality contain too few samples (*n <* 5) to produce meaningful results.

### Human prefrontal cortex atlas

We next evaluated `scMultiSDE` on the human prefrontal cortex atlas of Herring et al. [4], comprising 154,748 snRNA-seq and 87,339 snATAC-seq nuclei from 26 and 17 donors, respectively, across six developmental stages from gestation to adulthood. To compare with methods that cannot accommodate the full atlas, we benchmarked an 8,000-nucleus subset from each modality; `scMultiSDE` ranked first or second on five of seven integration metrics (Figure 2). On the complete dataset, it outperformed uniPort, the only comparator reported to scale to this setting, across the evaluated metrics (Supplementary Figure S1a).

The integrated latent space preserved broad cellular identities across modalities (Figure 3a). After harmonising the reference annotations into 16 cell types, RNA–ATAC centroid similarities were generally high for progenitor, excitatory-neuronal and glial populations (Supplementary Table S1). Alignment was weaker for several interneuron subtypes, notably VIP, PV-SCUBE3 and ID2. These populations were also poorly resolved by nearest-neighbour classification in the original ATAC measurements, suggesting that limited subtype resolution in one modality constrains cross-modal alignment. As the ATAC annotations in the source atlas were informed by RNA-based label transfer, these comparisons assess agreement with reference labels rather than independently established cell identities.

**Figure 3:**
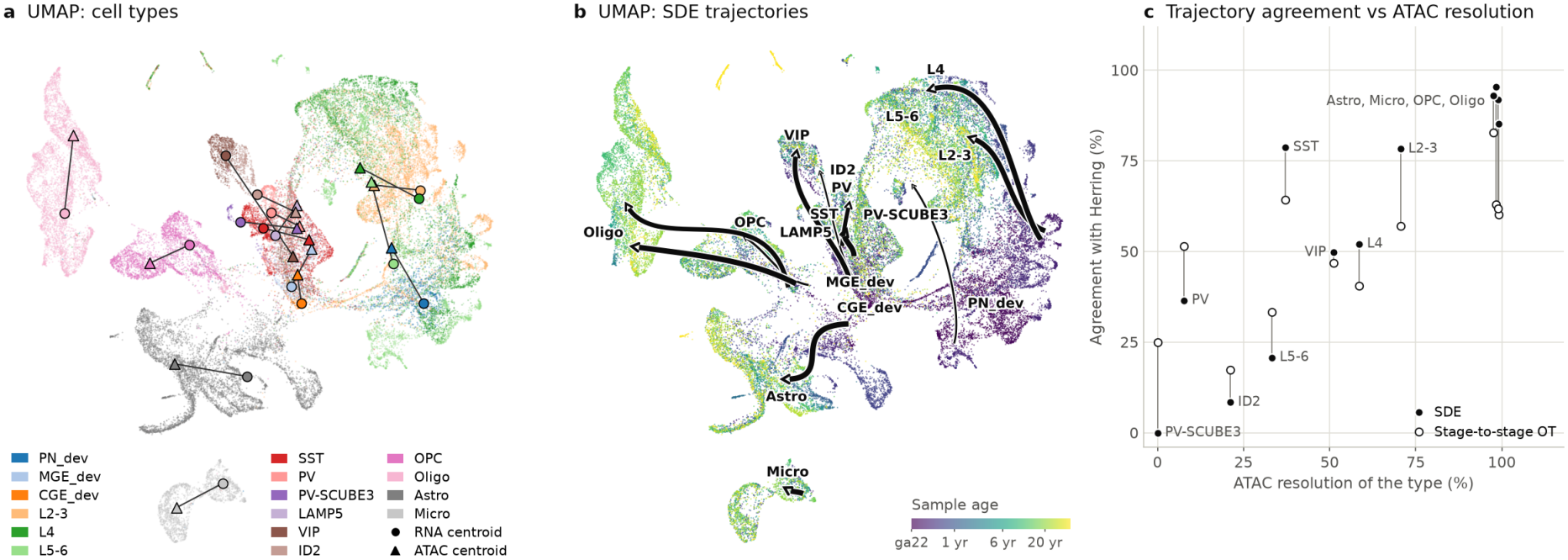
The latent space and dynamics learnt from the PFC data. (a) UMAP of learnt latents coloured by cell type (Supplementary Table S2), with each type’s RNA centroid (circle) and ATAC centroid (triangle) labelled on the map, joined by a line. Distances on the map are qualitative, see Supplementary Table S1 for a quantitative measure of cross-modal alignment in the latent space. (b) The same map coloured by sample age, with SDE trajectories in place of the hand-drawn arrows in Fig 2A of Herring et al. [4]. The arrows are medians of the corresponding SDE trajectories. (c) For the 12 mature types with an initial cohort, the share of the initial cohort that ends in the type vs the type’s ATAC resolution. Solid: Results based on the SDE. Hollow: a baseline that couples consecutive stages of latents by entropic optimal transport (*ϵ* = 0.01) in the same latent.

We then used the fitted neural SDE to reconstruct developmental flows through the same latent space (Figure 3b). Starting from gestational cohorts associated with developing cell populations, we simulated paths to adulthood and assigned their terminal identities afterwards using neighbouring adult nuclei. The plotted arrows summarise simulated paths reaching each destination, rather than prescribing individual cell fates. Under lineage-balanced sampling, 95% of gestational astrocyte paths, 93% of oligodendrocyte paths and 85% of microglial paths reached their corresponding adult populations, whereas recovery was weaker for some neuronal subtypes. Across 12 evaluable types, the fraction reaching the reference destination was associated with ATAC subtype resolution (Spearman’s *ρ* = 0.87); the SDE exceeded a stage-to-stage optimal-transport baseline for eight types (Figure 3c). These results support biologically plausible population flows, but do not identify the true fate of individual cells.

To assess whether the inferred dynamics also preserve molecular maturation programmes, we evaluated decoded RNA trajectories in held-out sequencing libraries. For each reference developmental trajectory, gestational nuclei from held-out RNA and ATAC libraries were encoded and propagated through the fitted SDE, with 50 simulated paths per nucleus. Paths were grouped post hoc by inferred adult destination, and their decoded expression profiles compared with held-out RNA observations. We assessed genes among the 5,000 modelled RNA features that overlap the developmentally variable genes reported by Herring et al. [4], grouped into rising, transiently rising, transiently falling and falling programmes (Figure 4). The SDE achieved higher or equal median gene-wise trajectory correlation than gene-wise Gaussian-process and linear-regression baselines in 13 of 16 cell-class-programme comparisons (Supplementary Table S3). Predictions initiated from ATAC alone also recovered some RNA developmental programmes, although accuracy varied across cell classes and trend categories, and no ATAC gestational starting nuclei were available for the CGE comparison. These are destination-conditioned reconstructions of held-out population trends, not prospective predictions of individual cell fate.

**Figure 4:**
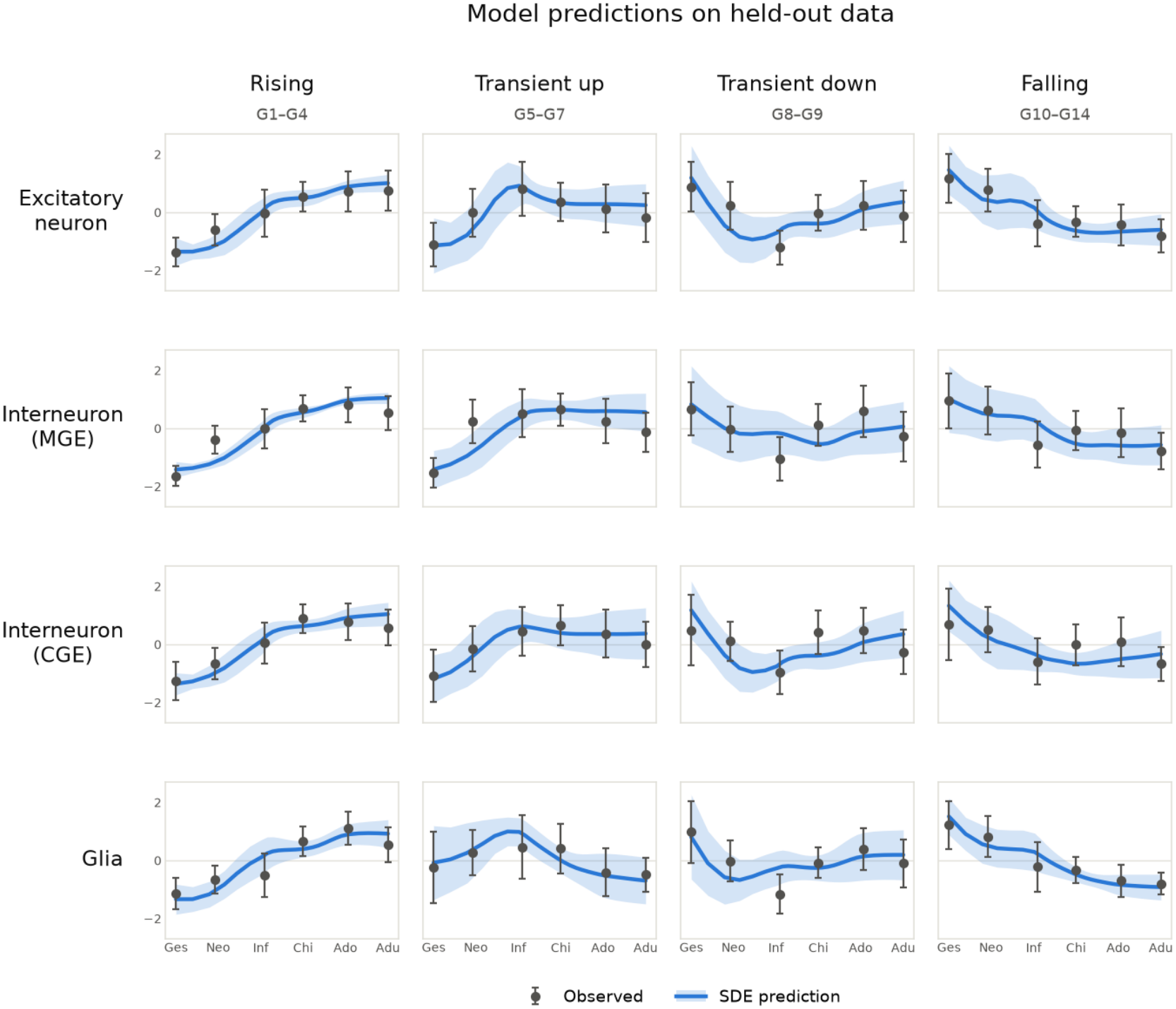
Recovery of developmental gene-expression programmes in held-out data. Rows represent four major cell classes and columns represent four developmental expression patterns: rising, transiently rising, transiently falling and falling. Genes were grouped according to the developmental trajectories and expression patterns identified by Herring et al. [4], retaining those represented in the model. Black points show observed mean expression, and blue curves show predictions from scMultiSDE, averaged across genes within each group after standardisation; shaded regions indicate *±*1 standard deviation across genes. Median gene-wise correlations with the observed courses are reported in Supplementary Table S3

To examine these reconstructions at the level of individual genes, we focused on astrocyte maturation, using four falling genes of the immature programme (*TNC, ID4, PTPRZ1* and *SYNE2* ) and four rising genes of the mature programme (*NDRG2, FGFR3, ALDH1A1* and *SLC1A2* ) reported by Herring et al. [4]. We encoded 300 gestational astrocyte nuclei from either the training or the held-out libraries, propagated them through the fitted SDE to each later stage and decoded the paths with the RNA decoder (Figure 5). The predicted courses followed the observed population-level trends of both programmes, and predictions from training and held-out nuclei closely agreed. As a control, 100 gestational non-astrocyte nuclei propagated in the same way showed consistently different expression changes for these genes, suggesting that the reconstructed trends reflect astrocyte-specific signal rather than a generic drift of the learnt dynamics.

**Figure 5:**
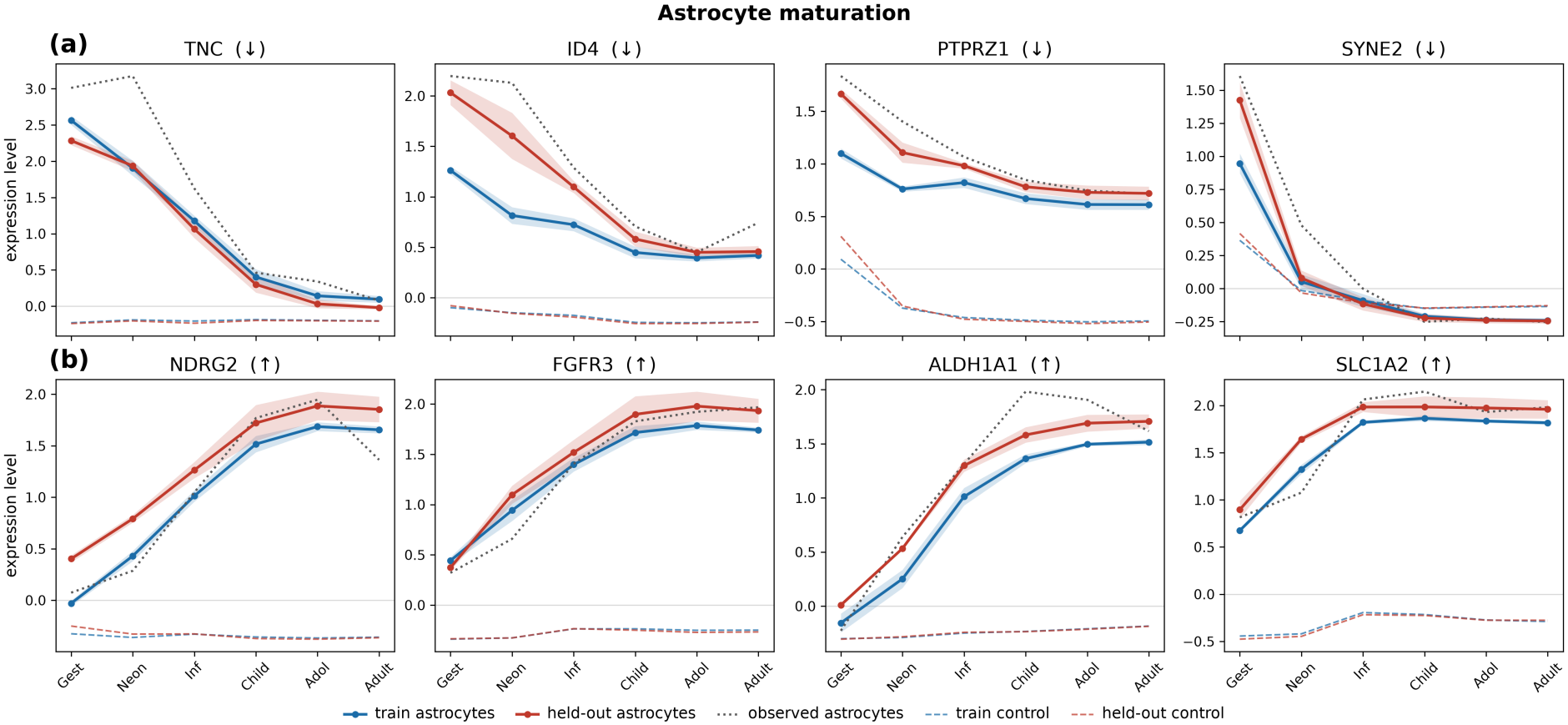
Astrocyte maturation at the level of individual genes. (a) The immature (*↓*) and (b) the mature (*↑*) programme of Herring et al. [4]. Solid lines are the predicted mean expression of Gestation astrocyte nuclei from the training (blue) or held-out (red) data, with shaded regions being the *±*1 standard error bands. Dashed lines are the predicted mean expression of the non-astrocyte RNA controls, propagated in the same way. Dotted lines are the observed mean over *all* RNA astrocyte nuclei of each stage, pooling the training and held-out data, which show the population-level expression. Results are averaged over three repeated fits.

Finally, uniform mini-batch sampling provided a check on dependence on lineage annotations. It retained broadly similar reference-trajectory agreement (eight of 12 types outperforming stage-to-stage transport; Spearman’s *ρ* = 0.80 between ATAC resolution and destination recovery) and programme reconstruction (14 of 16 comparisons matching or exceeding both regression baselines). However, ATAC-initiated neuronal pathways were substantially less consistently recovered, limiting the corresponding cross-modal evaluation. Thus, population-informed sampling can improve the recovery of some difficult developmental populations, while the principal dynamical signal is not completely dependent on lineage-balanced training.

## Discussion

We introduced `scMultiSDE`, a probabilistic model that integrates unpaired multimodal single-cell data across developmental stages and learns how the integrated cell population evolves over time. Modalities are aligned by matching their latent distributions within each stage, so the developmental stages act as a partial anchor in place of cell-level correspondence, and a latent neural SDE transports the shared latents forward in time, with predictions that can be decoded back into either modality. Because training relies only on distributional losses over minibatches, the model scales to atlases of hundreds of thousands of nuclei, a regime that methods based on cell-level coupling cannot reach. Across four benchmark datasets `scMultiSDE` ranked first or second in 23 of 27 dataset–metric comparisons, and on the full prefrontal cortex atlas it outperformed the only competing method that scales to this size.

Beyond integration benchmarks, the prefrontal cortex analyses suggest that the learnt dynamics carry biological signal. Simulated paths from gestational cohorts largely reached their expected adult destinations for glial lineages, reconstructed developmental expression programmes on held-out libraries more closely than gene-wise regression baselines in most comparisons, and partly recovered RNA programmes from chromatin accessibility alone. These are population-level reconstructions conditioned on destination, evaluated against reference annotations, and do not establish the fate of individual cells; in particular, the ATAC annotations of the source atlas were themselves informed by RNA-based label transfer.

The model also has limitations. First, the cross-modal loss matches distributions only, so it relies on the modalities sampling comparable populations at each stage and gives little signal for types that one modality does not resolve. Recovery of developmental destinations tracked the ATAC resolution of each type closely, and both alignment and trajectory recovery were weakest for interneuron subtypes that are poorly separated in the PFC ATAC data. Second, the best results on the PFC atlas used lineage-balanced sampling, which requires a coarse lineage annotation; uniform sampling preserved the main dynamical trends but recovered some ATAC-initiated neuronal pathways less consistently. Third, the model has no explicit donor or batch correction, because in developmental data donors are usually nested within stages: every donor in the PFC atlas is profiled at a single stage, with only one ATAC donor at the neonatal stage, and in the HC data eight of the ten time points come from a single donor. A naive batch correction could therefore absorb genuine developmental differences and make the model unidentifiable without careful data-specific treatment. Finally, the diffusion term depends on time but not on state, which limits how flexibly the model can represent state-dependent variability such as branching at lineage decisions.

Natural extensions include donor and batch correction that respects the nesting of donors within stages, state-dependent diffusion, sampling strategies that need no annotation and still recover poorly resolved populations, and application to more than two modalities and to other partially observed multimodal longitudinal settings.

## Methods

### Notation and data model

Let *M* be the total number of modalities. For the applications in this paper, *ℳ* = {RNA, ATAC} and *M* = 2 but extensions to more than two modalities are straightforward. We denote *d* as the dimension of the shared latent space and *t*_*i*_, *i* = 1, …, *T* be distinct measurement times. For simplicity, we assume that the time points are normalised to the range [0, 1] with *t*_1_ = 0 and *t*_*T*_ = 1. Let 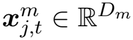 denote the observed data from cell *j* at time step *t* from modality *m*, where *D*_*m*_ is the number of features of modality *m*. We denote 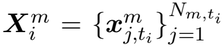 as the collection of samples from modality *m* and time *t*_*i*_ where 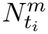 is the corresponding sample size, 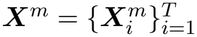 the collection of data from modality *m* regardless of the time points with total sample size *N* ^*m*^, and ***X***_obs_ = {***X***^*m*^}_*m∈ ℳ*_ the full multimodal dataset. We stress that we assume no cell-level correspondence between samples from different modalities or time points, which is a common setting in single cell data.

### Multimodal representation and fusion

In the first stage, we learn a single multimodal variational autoencoder that maps observations from different modalities into latent representations in a common latent space. For each modality *m*, let 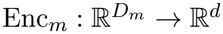 be the modality-specific encoder and 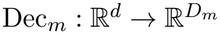 the corresponding decoder, each parameterised as a neural network. Denote 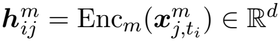 as the modality-specific encoder output of sample *j* at time *t*_*i*_ from modality *m*. These intermediate outputs from all modalities are then passed to a common fusion map 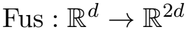 Denote 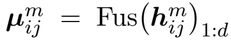 and 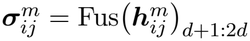 the first and second half of the fusion map output. Then we define the prior and variational posterior of each corresponding fused latent 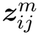 to be *N* (**0**, *I*_*d*_) and 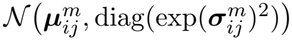 respectively.

Next, denote 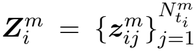 the collection of latents at time *t*_*i*_ from modality *m*, 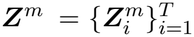 the collection of all latents from modality *m*. The multimodal VAE’s training objective is defined as

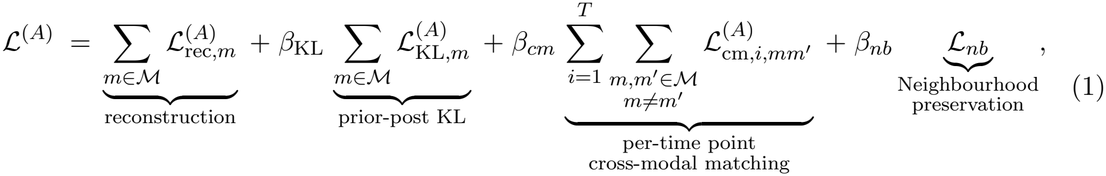

where *β*_KL_, *β*_*cm*_, *β*_*nb*_ *>* 0 are hyperparameters controlling the contribution of each term. The reconstruction term 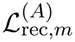 for each modality *m* is defined as

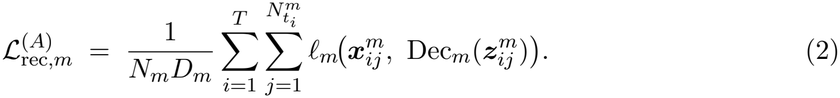

Here we set *ℓ*_RNA_ to be the squared error and *ℓ*_ATAC_ the Huber loss [22] with *δ* = 1, as we found the heavier-tailed ATAC residuals are fitted more robustly by a Huber loss than a squared error loss.

The second KL term 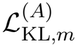 for each modality *m* is the Gaussian Kullback-Leibler divergence

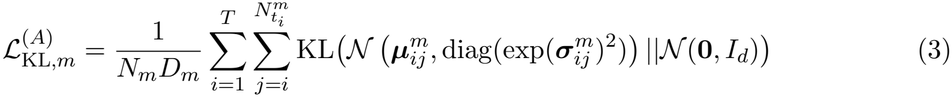

between the prior and the variational posteriors. Note that the first two terms correspond to the standard ELBO training objective of a VAE.

The third term is placed on pair of modalities: Since we assume no cell-level correspondence across modalities or time points, we have to minimise their *distribution* discrepancies. In the first stage we only focus on matching pairs of modalities at the same time point. In the second stage, a similar pair-wise matching will be performed at adjacent time points. Given a pair of modalities (*m, m*^*′*^) and a time point *t*_*i*_, denote 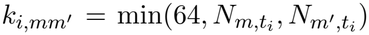, and *ℛ* and *A* two random subsets of latent vectors of size *k*_*s*_ drawn randomly and uniformly from 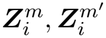, respectively. We then define the per-time point cross-modal matching loss at time point *t*_*i*_ between two modalities *m, m*^*′*^ as

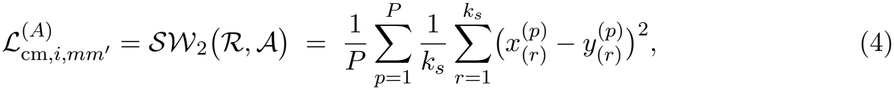

the (squared) sliced 2-Wasserstein distance [23] between the two random subsets of latent states computed by projecting both subsets of latent states onto *P* directions drawn uniformly from the unit sphere and averaging the closed-form one-dimensional cost. Here 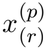 and 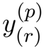 are the *r*th order statistics of the projections of *ℛ* and *A* onto direction *p*. We use *P* = 64 random directions.

The last term injects a preference on the neighbourhood configuration of the latent states in a similar fashion to MIND [20]. Specifically, for each modality *m*, denote ***X***^*m*^, ***Z***^*m*^ the pooled data and latent states from modality *m*, respectively, and *N*_*m*_ its sample size. As in Xing and Yau [20], one can summarise an external neighbour configuration of samples (e.g. graph-based neighbours) in the form of a pairwise affinity matrix 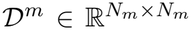, and construct a neighbourhood-aware regulariser

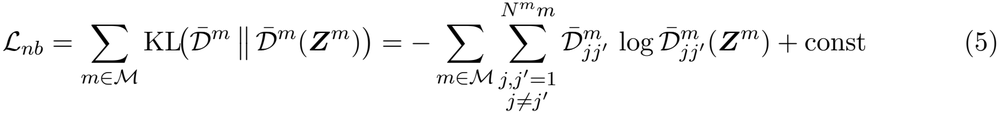

where *D*^*m*^ is the user-supplied external affinity matrix, *D*^*m*^(***Z***^*m*^) is the corresponding affinity matrix computed from the latent states whose entries take the *t*-SNE affinity form 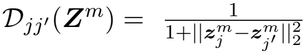 for all *j* ≠ *j*^*′*^ and *D*_*jj*_(***Z***^*m*^) = 0, where *j, j*^*′*^ = 1, …, *N* ^*m*^ and 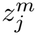 is the *j*th sample in ***Z***^*m*^, and 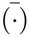 denotes normalising all entries in the matrix into a probability vector (i.e. all entries in the matrix are divided by the sum of all entries, and them the matrix is then flattened into a probability vector) [24]. Intuitively speaking, *ℒ*_*nb*_ encourages the latent states ***Z***^*m*^ to cluster in a manner that resembles the supplied neighbourhood structures. As in MIND, the regulariser acts as a *soft topological guide* in addition to other losses rather than a hard constraint. In this paper we set all *D*^*m*^ to be the corresponding *t*-SNE affinity matrices at perplexity 30. For mini-batch training, all affinity matrices in Equation 5 are replaced by sub-matrices indexed by the batch before the normalisation step.

### Latent developmental dynamics

The second stage aims to learn a directed stochastic flow on the shared latent space that transports latents from the initial time point along the developmental time axis. The training takes the trained encoders Enc_*m*_ from the first stage, fusion map Fus, decoders Dec_*m*_ as sensible starting points. All model components from the first stage are also trained alongside with the neural SDE. Let ***z***_*t*_ *∈* ℝ^*d*^ denote the latent state at (normalised) developmental time *t ∈* [0, 1], with *t* = 0, 1 correspond to the initial time *t*_*i*_ and last time *t*_*T*_, respectively. We parametrise and train a latent Neural stochastic differential equation [21],

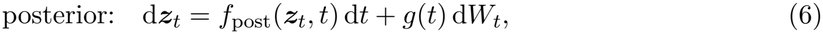

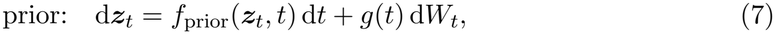

where *W*_*t*_ is a standard *d*-dimensional Wiener process, *f*_prior_ = **0** is the zero function, *f*_post_ : ℝ^*d*+1^ *→* ℝ^*d*^ a trainable, state-dependent drift network and 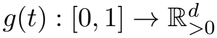 a trainable state-independent, time-varying diffusion network. We denote Flow(***z***, *t→t*^*′*^) the resulting stochastic map from a state ***z*** at time *t* to its evolved state at time *t*^*′*^ *≥ t*, and write ***z***_*t*_ = Flow(***z***_0_, 0 *→t*) when the trajectory is seeded at the initial time point.

Following the latent-SDE variational formulation [21], the divergence between the posterior and prior path measures is given by Girsanov’s theorem as a path-wise Kullback-Leibler functional accumulated along the trajectory,

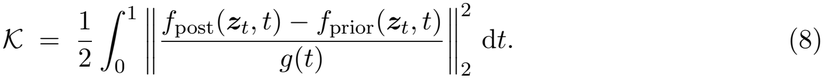

Intuitively speaking, *K* is a statistically principled regulariser that penalises volatile dynamics by pulling the trained vector field *f*_post_ toward *f*_prior_ = **0**.

The neural SDE is trained so that the SDE-transported latents match the observed latents at each stage. The dynamics alignment loss is a sum of (a) a *chained* term, which flows observed latents from a starting time point *t*_*i*_ through all subsequent time points and matches each snapshot to the observed latents of that time, and (b) a *pairwise* term, which matches consecutive time points. Formally, (b) is redundant as (a) already covers pairwise matching. But we found that including a separate pairwise term up-weights single-transition matching relative to multi-step propagation and stabilises the training, as the single-transition matching gives more local, clearer supervision signal than the long-horizon chained term where errors accumulate. We define the alignment loss as

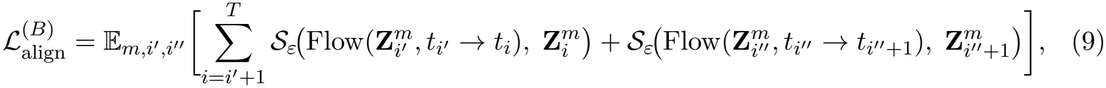

where 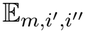 denotes the expectation with respect to the random sampling strategy of drawing *m* uniformly from *M* and *i*^*′*^, *i*^*′′*^ uniformly and independently from {1, …, *T −* 1}, 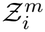 denotes the collection of observed latents from modality *m* at time point *t*_*i*_, and *S*_*ε*_ denotes the Sinkhorn divergence [25] taking the form

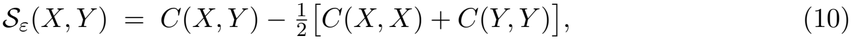

in which *C* is the entropic optimal-transport cost between the two empirical measures, and *ϵ* is the entropic regularisation strength. Throughout the paper we set *ϵ* = 0.05 following [13].

The neural SDE is also informed by reconstruction losses. First, we define 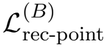 the *per-element* reconstruction loss in a similar fashion to Eqn (2) and summed over all modalities. We also define a *distributional* reconstruction loss that decodes a collection of *propagated* latents and matches them to the observed data of the stage it was propagated to. Denote

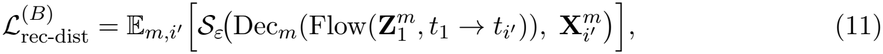

where 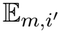 denotes the expectation with respect to the random sampling strategy of drawing *m* uniformly from *ℳ* and *i*^*′*^ uniformly and independently from {2, …, *T}*. Denote 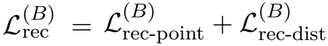.

Finally, to further stabilise the training process of Stage B, we introduce two regularisers that prevents the model from drifting freely from the Stage A reference point. Denote 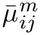 a *detached, frozen copy* of the posterior mean of the latent embedding associated with observed data 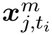 from Stage A, *θ*^(*A*)^(Dec_*m*_) the neural network weights of decoder associated with modality *m* from Stage A and *θ*(*·*) the collection of trainable weights in a neural network. Denote *W*_*m*_ the number of parameters in the decoder associated with modality *m*. Define

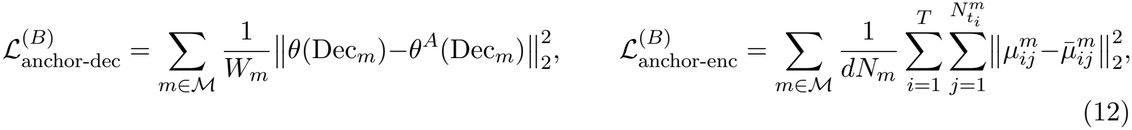

two regularisers pulling the modality-specific encoders and decoders towards the Stage A reference point. Note that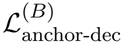 regularises the decoder weights rather than the outputs. This is because we want to prevent the regulariser from interfering with the reconstruction losses. Denote 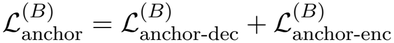

Collecting all terms, the Stage B objective is

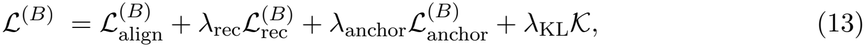

where *λ*_rec_, *λ*_anchor_, *λ*_KL_ *≥* 0 control the contributions of the corresponding terms. Similarly to Stage A, all parameters are trained using stochastic gradient descent and batched version of the losses.

#### Minibatch sampling strategies

In batched training, each collection 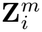 or 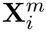 is replaced at every training step by a random batch of cells drawn from it. When there is no extra information available, one can construct such batches by *uniform sampling*, i.e. every cell of time point *t*_*i*_ is equally likely to be drawn. We treat it as the default setting. However, if external information such as cell lineage is available, one can then utilise this information to design an alternative sampling strategy. For example, one can use cell lineage information to draw batches using *lineage-balanced sampling* : Suppose every cell is assigned to one of *G* lineages using an external annotation. The batches are then drawn so that every lineage keeps the same share of a batch at all time points. Formally, let 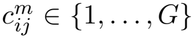 denote the lineage of cell *j* at time *t*_*i*_ in modality *m, N*_*m,tᵢ*,*g*_ the number of cells of lineage *g* at *t*_*i*_, and 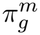 the proportion of lineage *g* among the cells of modality *m* pooled over all time points. Cell *j* is then drawn with probability 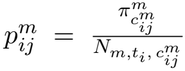, so that lineage *g* makes up (in expectation) a share 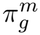 of every batch at all time point, while cells of the same lineage remain equally likely. Uniform sampling is the special case *G* = 1. Intuitively speaking, *lineage-balanced sampling* reweights the cells so that it keeps the lineage composition of the batches relatively stable over time, and therefore reduce the variability in the per-batch matching losses and stabilise the SDE training. We stress that lineage labels enter training only through the batch sampling probabilities 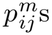. They appear in no term of Eqn (13) (i.e. the model sees no explicit lineage labels on individual cells as supervised learning signals or distribution matching anchors), and do not inform the computation of *S*_*ε*_ or the underlying OT costs.

### Benchmarking metrics

For the benchmarking experiment, we report seven metrics that can be grouped into four categories: (1) *Temporal consistency* which is measured by `time_corr`, the distance correlation [26] between each sample’s latent position and its corresponding time point. This metric measures how strongly the arrangement of samples in the latent space reflects their developmental time. (2) *Latent structure* which is measured by `nmi`, the mean of the per-modality normalised mutual information of the latents using the annotated cell type as labels, and `batch_entropy`, the mean Shannon entropy of the modality labels (RNA or ATAC in this example) among each sample’s 100 nearest neighbours in the joint latent space. The former measures the quality of the resulting per-modality clustering of the latents, while the latter measures how well the two modalities are mixed/integrated in the joint latent space. Higher means better for both metrics. (3): *Cross-modal transfer* which is measured by the label transfer accuracy [27] `lta_time` and `lta_type`. Specifically, we follow [27] and [18], train a 50-nearest-neighbour classifier using the latents (as inputs) and labels from ATAC modality, use the trained classifier to predict the label of latents from the RNA modality, and report the prediction accuracy, using time points as the label for `lta_time` and cell types for `lta_type`. These metrics quantifies whether samples at the same time point or of the same cell type from the two modalities occupy the same neighbourhoods of the shared latent space. (4)*Rare-type resolution* which is measured by `rna_rare_sil` and `atac_rare_sil` in [18]. Specifically, within each modality’s latent space, we take the top 3 least frequent annotated cell type (i.e. the top 3 rarest type), create auxiliary binary label indicating every sample as belonging to the rarest group or not, and report the mean silhouette score of that type’s samples under this one-vs-rest partition. Intuitively speaking, these metrics reflect how well the biological relevant information of these rare type samples is preserved by the latents in the sense that higher score means the rare type forms distinct groups in the latent space apart from all other types, and lower means the latents are blended into other types.

### Analyses of the prefrontal cortex atlas

#### Training and cell-type harmonisation

Unless stated otherwise, models for the PFC atlas were trained with lineage-balanced sampling, using the annotation of six lineages in the source atlas [4] to set the batch sampling probabilities of Stage B; no other annotation was used in training. For evaluation only, we aggregated the fine-grained cell-type labels of both modalities into 16 common types (Supplementary Table S2); nuclei whose labels fall outside these types (1.6% of RNA and 1.2% of ATAC nuclei) were excluded from scoring. Cross-modal alignment of each type was measured by the cosine similarity between the means of its RNA and its ATAC latents (Supplementary Table S1). To quantify how well each modality resolves a type in the observed data, we assigned every nucleus the majority label of its 30 nearest neighbours in the preprocessed data space of its own modality, and report for each type the proportion of its nuclei assigned their own type; we refer to this proportion in the ATAC modality as the type’s ATAC resolution.

#### Simulated developmental trajectories

For each mature cell type, we took its Gestation nuclei in the type’s annotated developing sub-clusters as an initial cohort, encoded them into the shared latent space and propagated them to adulthood with the fitted SDE. Each simulated path was assigned a terminal cell type by a majority vote of the 30 nearest observed adult nuclei in the latent space. In Figure 3b, for each type we plot the median of the sampled paths that end in that type, with width proportional to their share of the initial cohort, and draw an arrow only when this share is at least 5%. For OPC we retained paths ending in either OPC or Oligo and drew one arrow to each, the latter corresponding to the dashed arrow in Fig. 2A of Herring et al. [4]. LAMP5 was excluded because none of its Gestation nuclei lies in an annotated developing sub-cluster, leaving 12 mature types with an initial cohort. For each of these types we report the share of its initial cohort that ends in the type, averaged over three fits (Figure 3c). As a baseline, we coupled the latents of consecutive stages (*ϵ* = 0.01) in the same latent space, chained the couplings from Gestation to adulthood, and computed the same share.

#### Held-out evaluation of expression programmes

For each stage and each modality we held out all nuclei of one sequencing library, each library coming from a single donor and modality, giving six held-out RNA libraries and five held-out ATAC libraries; the neonatal stage has a single ATAC library, which was kept for training. Models were trained on the remaining data only. Herring et al. [4] report developmentally variable genes for 14 major developmental trajectories, each defined by its mature destination type, and assign each gene within a trajectory to one of 14 trend types (G1-G14), which we coarsened into rising (G1-G4), transiently rising (G5-G7), transiently falling (G8-G9) and falling (G10-G14). We grouped the trajectories into the four non-progenitor cell-type classes of Supplementary Table S2 by their destination and pooled their genes, retaining each gene’s trend label within its trajectory and restricting to the 5,000 genes used by the model. For each trajectory, we took its initial cohort from the held-out Gestation libraries of both modalities, encoded it with the trained encoders and propagated it to adulthood with the fitted SDE, sampling 50 paths per nucleus. We retained the paths whose terminal type, assigned as above, is the trajectory’s destination, decoded them at each stage with the RNA decoder and averaged over paths to obtain a predicted expression course for each gene. The observed course of a gene within a trajectory is its mean expression over the trajectory’s nuclei in the held-out RNA library of each stage, namely its initial cohort at Gestation and its destination type at later stages. Agreement between predicted and observed courses was measured gene-wise by Pearson correlation, and we report the median over the genes pooled within each cell-class-trend pair (Supplementary Table S3); the courses shown in Figure 4 are averages of the standardised courses over the same genes. We compared against two baselines fitted separately for each gene in each trajectory on the training data, a linear regression and a Gaussian process regression of mean expression on log age. Cross-modal predictions were obtained in the same way using held-out ATAC initial cohorts only; no ATAC Gestation nuclei in the held-out libraries belong to the initial cohorts of the CGE interneuron trajectories, so this comparison is unavailable for that class.

#### Astrocyte maturation

For the gene-level analysis in Figure 5, we drew 300 Gestation astrocyte nuclei from both modalities, from either the training or the held-out libraries, propagated them with the fitted SDE to the time of each later stage, decoded them with the RNA decoder and averaged the predicted expression. Predictions were compared with the observed mean expression over all RNA astrocyte nuclei of each stage, pooling training and held-out data. As a control, 100 non-astrocyte Gestation nuclei were propagated and decoded in the same way. Results are averaged over three fits.

#### Sensitivity to lineage-balanced sampling

Lineage-balanced sampling is the only point at which external annotation enters training, so we assessed how much the PFC results depend on it by refitting the model with uniform sampling, i.e. the special case *G* = 1 in which every nucleus of a given stage and modality is equally likely to be drawn. Under this setting no annotation of any kind is used in training, and all cell-type and lineage labels enter only at evaluation. All other components were kept unchanged, including the architecture, the Stage A and Stage B objectives, the hyperparameters, the number of training steps, the held-out libraries and the number of repeated fits.

We then repeated each analysis above on the uniformly trained models without modification: the type-conditional cross-modal alignment, the simulated trajectories from the same initial cohorts with terminal types assigned by the same 30-nearest-neighbour vote, the Spearman correlation between destination recovery and ATAC resolution, the comparison against the stage-to-stage optimal-transport baseline, and the held-out reconstruction of developmental expression programmes from both modalities and from ATAC alone. The Gaussian-process and linear baselines do not depend on the sampling strategy, so they were not refitted. Results under uniform sampling are reported in Supplementary Table S4, Figure S3 and Figure S2.

## Data availability

The human cortex dataset (HC) has 2,277 nuclei of the developing human neocortex from twelve donors at ten different ages [6]. The human organoid dataset (HO) has 10,000 metacells of brain organoids grown from three induced pluripotent and one embryonic stem cell line at eleven time points [5]. The *Drosophila* dataset (DR) has 2,738 RNA and 4,246 ATAC nuclei of whole embryos at eleven time points [3]. The mouse neocortex dataset (MN) has 6,098 RNA and 1,914 ATAC cells of the somatosensory and motor cortex profiled at three postnatal ages [2]. For all four datasets, we follow the same subsampling and preprocessing procedure as in [18]. The pre-processed data for all four datasets can be found at the following repository https://doi.org/10.6084/m9.figshare.27420657.v2. Human prefrontal cortex data (GSE168408) [4] contains 154,748 nuclei profiled by snRNA-seq and 87,339 nuclei profiled by snATAC-seq, without cell-level correspondence between the two modalities, from 26 donors spanning six developmental stages. The count matrices and cell annotations are publicly available from the authors’ Google Cloud Storage bucket gs://neuro-dev. We follow the preprocessing and normalisation steps in [18]. The preprocessed data is available at https://doi.org/10.6084/m9.figshare.34971253.

## Reproducibility

The implementation of the proposed method is available at https://github.com/hwxing3259/mtscvae alongside with configuration files for reproducing the trained models and scripts used to generate the benchmarking figures. Trained models, preprocessed data and relevant results are available at https://doi.org/10.6084/m9.figshare.34971253.

## Acknowledgements

The authors are supported by an EPSRC Turing AI Acceleration Fellowship (Grant Ref: EP/V023233/1) and the Pioneer Center for Statistical and computational Methods for Advanced Research to Transform Biomedicine (SMART-Biomed), DNRF grant number P4.

## Supplementary Information

### Supplementary Figures

**Supplementary Figure S1:**
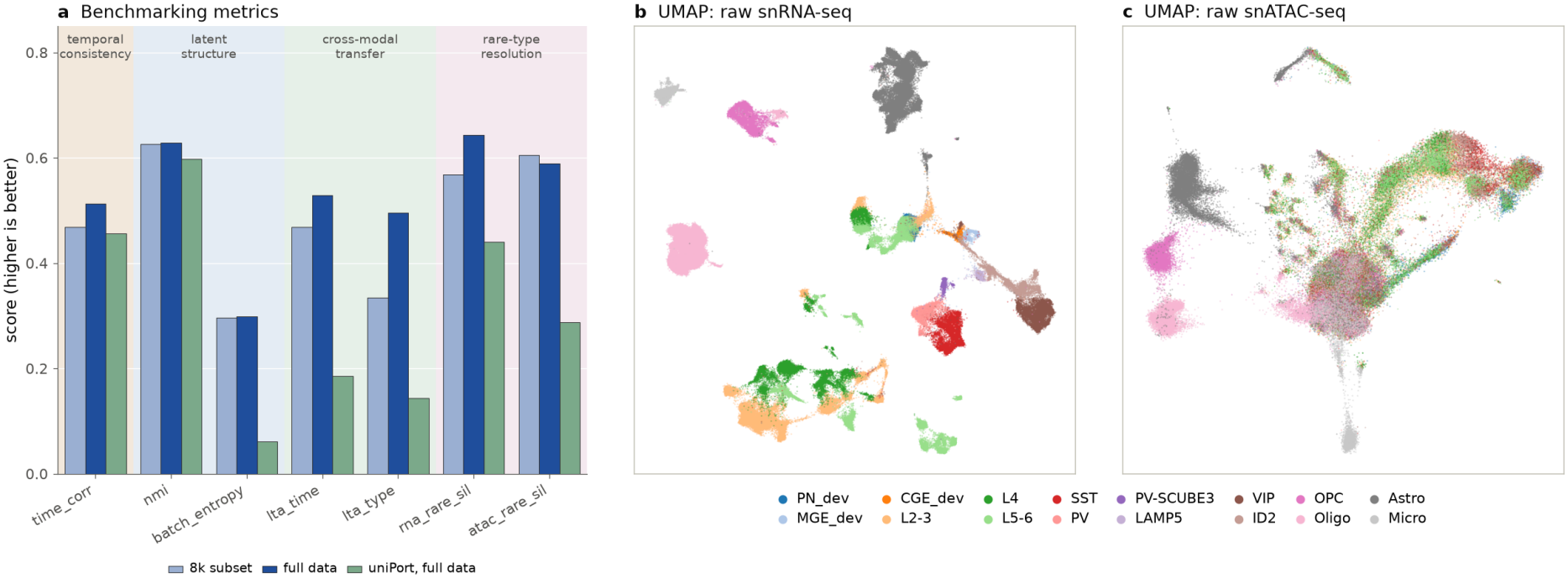
Additional results on PFC data. (a) The 7 benchmarking metrics for our model trained on the full training data and on the 8K subset, averaged over three fits. We also report the metrics for uniPort (the only competing method that scales to the full data scale) trained on the full data. (b, c) UMAP of raw data from the snRNA-seq (b) and snATAC-seq (c) modality of the PFC data, coloured by the 16 cell types of Supplementary Table S2. Note that these figures are based on the observed data and *do not* depend on any model fit.

**Supplementary Figure S2:**
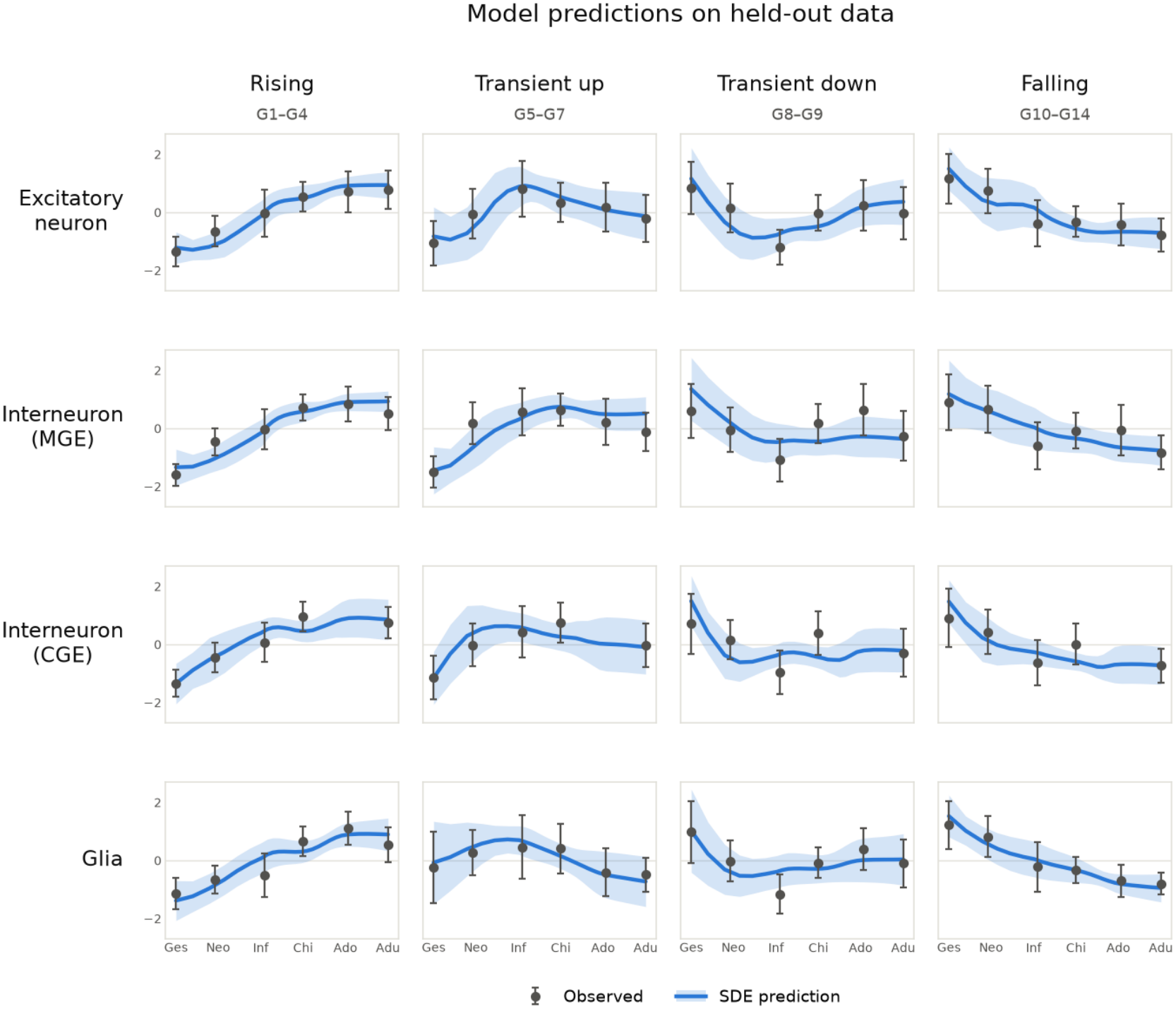
Expression predictions on held-out data under uniform minibatch sampling. As **??**, but for models trained with uniform minibatch sampling. Rows are the cell-type classes of Supplementary Table S2 other than the progenitors, which have no developmental trajectory of their own; columns are the four coarsened trend classes. Each panel pools the developmentally variable genes listed by Herring et al. [4] for the trajectories whose destination lies in the row’s class and whose trend label within that trajectory lies in the column’s class. Black points show the observed and blue curves the predicted standardised expression on the held-out libraries, averaged over the pooled genes; error bars and shaded regions indicate *±*1 standard deviation across genes. Results are averaged over three fits. Median gene-wise correlations are reported in **??**.

**Supplementary Figure S3:**
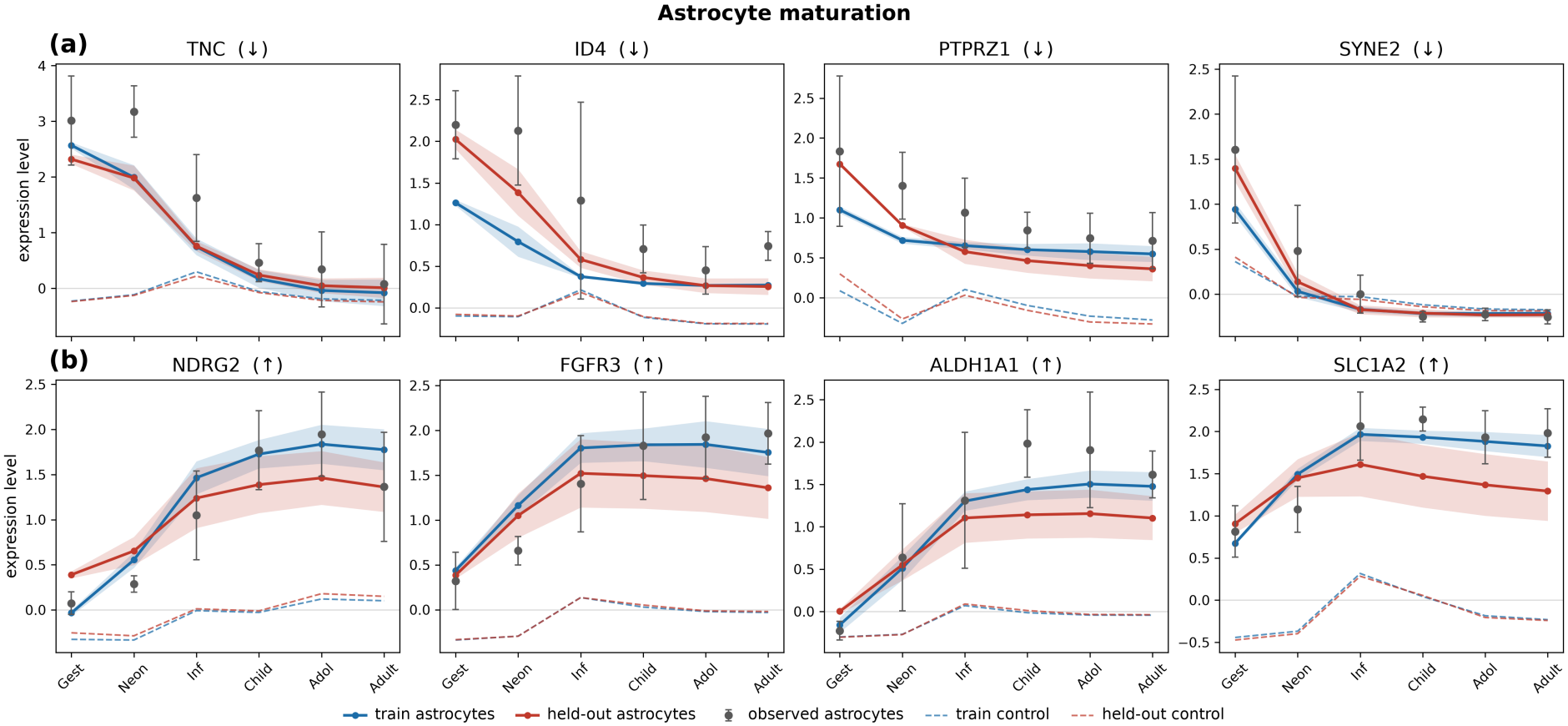
Astrocyte maturation at the level of individual genes under uniform mini-batch sampling. (a) The immature (*↓*) and (b) the mature (*↑*) programme of Herring et al. [4]. Solid lines are the predicted mean expression of Gestation astrocyte nuclei from the training (blue) or held-out (red) data, with shaded regions being the *±*1 standard error bands. Dashed lines are the predicted mean expression of the non-astrocyte RNA controls, propagated in the same way. Dotted lines are the observed mean over *all* RNA astrocyte nuclei of each stage, pooling the training and held-out data, which show the population-level expression. Results are averaged over three repeated fits.

**Supplementary Table S1:** Cross-modal alignment conditional on cell type. Cosine similarities between the RNA and the ATAC latent centroids of each cell type. We report the mean based on 3 repetitions with standard deviation in parenthesis. *n*_RNA_ and *n*_ATAC_ are the total number of samples from the corresponding modality.

|  | *progenitor* |  |  | *excitatory neuron* |  |  | *glia* |  |  |  |
|  | PN_dev | MGE_dev | CGE_dev | L2-3 | L4 | L5-6 | OPC | Oligo | Astro | Micro |
|---|---|---|---|---|---|---|---|---|---|---|
| *n*<sub>RNA</sub> | 3,827 | 1,612 | 988 | 24,316 | 14,668 | 16,558 | 11,145 | 23,450 | 25,053 | 5,672 |
| *n*<sub>ATAC</sub> | 5,065 | 1,868 | 364 | 15,315 | 11,443 | 7,892 | 6,991 | 8,794 | 12,615 | 4,651 |
| cosine similarity | 0.93<br>(±0.02) | 0.96<br>(±0.01) | 0.97<br>(±0.02) | 0.88<br>(±0.19) | 0.82<br>(±0.09) | 0.73<br>(±0.05) | 0.98<br>(±0.01) | 0.93<br>(±0.04) | 0.91<br>(±0.05) | 0.79<br>(±0.05) |
|  | *interneuron (MGE)* |  |  |  | *interneuron (CGE)* |  |  |  |  |  |
|  | SST | PV | PV-SCUBE3 | LAMP5 | VIP | ID2 |  |  |  |  |
| *n*<sub>RNA</sub> | 7,491 | 3,848 | 987 | 837 | 6,868 | 4,930 |  |  |  |  |
| *n*<sub>ATAC</sub> | 4,375 | 1,768 | 152 | 52 | 2,451 | 2,490 |  |  |  |  |
| cosine similarity | 0.91<br>(±0.06) | 0.66<br>(±0.31) | 0.40<br>(±0.55) | 0.69<br>(±0.40) | −0.04<br>(±0.34) | 0.48<br>(±0.59) |  |  |  |  |

**Supplementary Table S2:** Coarsening cell types in PFC data. The 16 coarse cell types are aggregated from the labels in Herring et al. [4]. Labels outside these types (1.6% of RNA and 1.2% of ATAC) are excluded from scoring.

| Class | Type | RNA label(s) | ATAC label(s) | *n*<sub>RNA</sub> | *n*<sub>ATAC</sub> |
|---|---|---|---|---|---|
| Progenitor | PN_dev | PN dev | PN dev | 3,827 | 5,065 |
|  | MGE_dev | MGE dev | MGE dev-1, MGE dev-2 | 1,612 | 1,868 |
|  | CGE_dev | CGE dev | CGE dev | 988 | 364 |
| Excitatory neuron | L2-3 | L2-3 CUX2 | 10 L2, L3 and L2/3 labels | 24,316 | 15,315 |
|  | L4 | L4 RORB | 5 L4 RORB labels | 14,668 | 11,443 |
|  | L5-6 | L5-6 THEMIS, L5-6 TLE4 | 8 L5/6 labels | 16,558 | 7,892 |
| Interneuron (MGE) | SST | SST | 9 SST (and PV SST) labels | 7,491 | 4,375 |
|  | PV | PV | 4 PV labels | 3,848 | 1,768 |
|  | PV-SCUBE3 | PV SCUBE3 | PV SCUBE3, PV SCUBE3 dev | 987 | 152 |
|  | LAMP5 | LAMP5 NOS1 | LAMP5 CA1 | 837 | 52 |
| Interneuron (CGE) | VIP | VIP | 9 VIP labels | 6,868 | 2,451 |
|  | ID2 | ID2 | 6 ID2, CCK, LAMP5 LCP2 and NMBR labels | 4,930 | 2,490 |
| Glia | OPC | OPC | OPC | 11,145 | 6,991 |
|  | Oligo | Oligo | 6 Oligo labels | 23,450 | 8,794 |
|  | Astro | Astro | 6 Astro labels | 25,053 | 12,615 |
|  | Micro | Micro | Micro, Micro out | 5,672 | 4,651 |

### Supplementary Tables

**Supplementary Table S3:** Accuracy of held-out predictions. Each cell is the median (over the pooled genes within the cell type-trend pair or over all pooled genes within the cell type) of the Pearson correlation between each gene’s predicted (by the corresponding model) and observed courses across the held-out RNA data. Best performing ones are highlighted in **boldface**. The ATAC-only row of Interneuron (CGE) is empty since there are no corresponding annotated nuclei from which these trajectories start among the held-out Gestation-stage ATAC data.

| Cell type | Method | Rising | Transient up | Transient down | Falling | All |
|---|---|---|---|---|---|---|
| Excitatory neuron | SDE | **0.70** | **0.46** | **0.43** | **0.64** | **0.63** |
|  | SDE, ATAC-only | 0.69 | 0.31 | 0.21 | 0.20 | 0.51 |
|  | GP | 0.66 | 0.24 | 0.35 | 0.47 | 0.53 |
|  | Linear | 0.65 | 0.14 | 0.30 | 0.60 | 0.57 |
| Interneuron (MGE) | SDE | **0.65** | **0.13** | 0.19 | 0.33 | **0.49** |
|  | SDE, ATAC-only | 0.65 | 0.12 | 0.22 | 0.18 | 0.47 |
|  | GP | 0.59 | −0.02 | **0.27** | 0.15 | 0.41 |
|  | Linear | 0.58 | −0.13 | 0.19 | **0.38** | 0.45 |
| Interneuron (CGE) | SDE | **0.73** | **0.41** | **0.28** | **0.41** | **0.59** |
|  | SDE, ATAC-only | No ATAC starting nuclei |  |  |  |  |
|  | GP | 0.66 | 0.23 | 0.19 | 0.18 | 0.47 |
|  | Linear | 0.60 | 0.10 | 0.18 | 0.35 | 0.46 |
| Glia | SDE | **0.71** | **0.64** | 0.36 | **0.76** | **0.71** |
|  | SDE, ATAC-only | 0.69 | 0.62 | 0.26 | 0.65 | 0.67 |
|  | GP | 0.67 | 0.55 | 0.29 | 0.68 | 0.66 |
|  | Linear | 0.66 | 0.54 | **0.37** | 0.69 | 0.67 |

**Supplementary Table S4:** Accuracy of held-out predictions under uniform minibatch sampling. Each cell is the median (over the pooled genes within the cell type-trend pair or over all pooled genes within the cell type) of the Pearson correlation between each gene’s predicted (by the corresponding model) and observed courses across the held-out RNA data. Best performing ones are highlighted in **boldface**. The ATAC-only row of Interneuron (CGE) is empty since there are no corresponding annotated nuclei from which these trajectories start among the held-out Gestation-stage ATAC data. Results are averaged over three repeated fits.

| Cell type | Method | Rising | Transient up | Transient down | Falling | All classes |
|---|---|---|---|---|---|---|
| Excitatory neuron | SDE | **0.71** | **0.53** | **0.52** | **0.65** | **0.65** |
|  | SDE, ATAC-only | 0.68 | 0.34 | 0.24 | 0.43 | 0.55 |
|  | GP | 0.68 | 0.28 | 0.39 | 0.47 | 0.55 |
|  | Linear regression | 0.67 | 0.16 | 0.33 | 0.60 | 0.57 |
| Interneuron (MGE) | SDE | **0.67** | **0.19** | 0.23 | **0.45** | **0.55** |
|  | SDE, ATAC-only | 0.60 | 0.11 | 0.37 | 0.39 | 0.49 |
|  | GP | 0.62 | 0.01 | **0.29** | 0.16 | 0.44 |
|  | Linear regression | 0.58 | −0.10 | 0.20 | 0.37 | 0.46 |
| Interneuron (CGE) | SDE | 0.65 | **0.35** | **0.20** | **0.45** | **0.51** |
|  | SDE, ATAC-only | No ATAC starting nuclei |  |  |  |  |
|  | GP | **0.69** | 0.21 | 0.18 | 0.14 | 0.44 |
|  | Linear regression | 0.64 | 0.05 | 0.16 | 0.41 | 0.47 |
| Glia | SDE | **0.70** | **0.62** | **0.48** | **0.75** | **0.71** |
|  | SDE, ATAC-only | 0.68 | 0.49 | 0.38 | 0.72 | 0.67 |
|  | GP | 0.67 | 0.55 | 0.29 | 0.68 | 0.66 |
|  | Linear regression | 0.67 | 0.54 | 0.36 | 0.69 | 0.67 |

